# Urinary Proteomic Signatures in Mice with Proximal Tubule Megalin Deficiency

**DOI:** 10.64898/2026.12.06.771710

**Authors:** Liyuan Zhu, Michael K. Franklin, Deborah A. Howatt, Jessica J. Moorleghen, Abigail Burrows-Franco, Motoko Yanagita, Alan Daugherty, Hong S. Lu

## Abstract

Proximal tubule-specific megalin deficiency (PTC-LRP2^-/-^) induces severe tubulointerstitial nephritis in male, but not female, mice following prolonged Western diet feeding. To identify early molecular signatures preceding overt renal pathology, we performed urinary proteomic profiling after 2 weeks of normal or Western diet feeding in both male and female PTC-LRP2^+/+^ and PTC-LRP2^-/-^ littermates. Among 1,327 identified proteins, urinary proteomic alterations were driven predominantly by PTC-LRP2 genotype, followed by sex. Western diet-fed PTC-LRP2^-/-^ males exhibited increased urinary abundance of 46 proteins associated with metabolic stress, inflammation, and tissue remodeling. MMP3 was the only protein exhibiting a significant genotype-by-sex-by-diet interaction after multiple-testing correction, highlighting its potential as an early biomarker of progressive kidney disease.

## MANUSCRIPT

Megalin (low-density lipoprotein receptor-related protein 2; LRP2) is an endocytic receptor abundantly expressed in renal proximal tubule cells (PTCs), where it mediates the uptake of numerous proteins filtered through the glomerulus, including several components of the renin-angiotensin system (RAS) that regulate blood pressure and kidney function.^1-3^ We demonstrated previously that 12 weeks of Western diet feeding induced severe tubulointerstitial nephritis in male, but not female, mice with PTC-specific megalin deficiency (PTC-LRP2^-/-^).^4^ In contrast, after only 2 weeks of Western diet feeding, although megalin deletion in PTCs was confirmed and urinary loss of multiple proteins was detected, kidney histology and glomerular filtration rate remained unchanged, indicating that alterations in tubular protein handling preceded the development of overt renal pathology. However, the molecular composition of the urinary proteome and its alterations during this early stage remain poorly characterized. Therefore, we performed urinary proteomic profiling to determine whether early genotype-, sex-, and diet-dependent molecular signatures could be identified before structural kidney damage became apparent.

Urine samples were collected from male and female PTC-LRP2^+/+^ and PTC-LRP2^-/-^ littermates after 2 weeks of normal or Western diet feeding (Figure A). Mass spectrometry-based urinary proteomic profiling identified 1,327 proteins. Of these, 57 proteins were excluded from subsequent analyses because their detection frequencies did not exceed 60% even in urine samples from PTC-LRP2^-/-^ mice. The remaining 1,270 proteins were analyzed using a 2 × 2 × 2 factorial design with genotype, sex, and diet as experimental factors. Among these proteins, 584 proteins detected in ≥60% of samples across all groups were analyzed using relative protein abundance as quantitative outcomes, whereas 686 proteins detected in only a subset of groups were analyzed using protein detection status (presence or absence) as a binary outcome (Figure B).

Principal component analysis showed that urinary proteomic profiles were separated primarily by genotype and secondarily by sex, consistent with LRP2 deficiency being the predominant determinant of early alterations in the urinary proteome (Figure C). Compared with PTC-LRP2^+/+^ littermates, PTC-LRP2^-/-^ mice exhibited widespread increases in the urinary abundance of filtered proteins, including those with molecular weights below 30 kDa, including β2-microglobulin (B2M), lysozyme 2 (LYZ2), and retinol-binding protein 4 (RBP4), and as well as those above 30 kDa, such as vitamin D-binding protein (GC). Urinary profiles of RAS components were also altered: angiotensinogen (AGT) abundance increased by 3.8 log2 units, and renin (REN1) was detected in all PTC-LRP2^-/-^ mice but in only 10 of 21 PTC-LRP2^+/+^ mice. Urinary abundance of lipocalin 2 (LCN2), a marker of renal injury, was also markedly increased. These findings are consistent with the established role of megalin in the reabsorption of glomerular-filtered proteins and demonstrate that megalin deficiency alters the urinary excretion of a broad spectrum of proteins involved in vitamin transport, immune function, and RAS regulation.

Building on this initial analysis of genotype effects, we sought to identify early urinary proteomic signatures that might explain why progressive renal damage was more severe in male than in female PTC-LRP2^-/-^ mice fed a Western diet. We compared male PTC-LRP2^-/-^ mice fed Western diet (M-KO-WD) with 3 comparison groups: male PTC-LRP2^+/+^ mice fed Western diet (M-WT-WD) to assess genotype effects; female PTC-LRP2^-/-^ mice fed Western diet (F-KO-WD) to assess sex effects; and male PTC-LRP2^-/-^ mice fed normal diet (M-KO-ND) to assess diet effects (Figure D). Forty-six proteins exhibited higher urinary abundance in M-KO-WD mice than in each of the 3 comparison groups. These included extracellular matrix-associated proteins (MMP3, THBS4, TGFBR3, and COL5A1), mitochondrial proteins (ALDH2, HSPA9, CYCS, and ACADL), proteins involved in cellular processes (MAN1A1, EEF2, and EFNA1), and immune-related proteins (C1QTNF3 and GAS6). Gene Ontology biological process (GO:BP) enrichment analysis of these 46 proteins revealed enrichment of biological processes related to MAPK signaling cascades, blood pressure regulation, epithelial cell proliferation, and tissue remodeling (Figure E).

We next identified proteins that were most specific to M-KO-WD across all 8 groups. Twenty-four proteins exhibited the highest urinary abundance in M-KO-WD (Figure F), with MMP3, MAN1A1, HSPA9, and ALDH2 having the lowest P values for the genotype × sex × diet interaction. MAN1A1, HSPA9, and ALDH2 are involved in protein modification, mitochondrial function, and reactive aldehyde detoxification, respectively; however, their 3-way interactions were no longer statistically significant after correction for multiple testing. MMP3, an extracellular matrix protease involved in tissue remodeling and immune regulation, exhibited markedly increased urinary abundance in M-KO-WD mice and was the only protein for which the genotype × sex × diet interaction remained statistically significant after correction for multiple testing. Notably, human studies have associated circulating MMP3 with chronic kidney disease severity.^5^

Collectively, megalin deletion in PTCs resulted in widespread increases in the urinary abundance of proteins, including RAS components, vitamin carriers, and proteins associated with cellular metabolism and function. The combination of male sex and Western diet feeding was associated with additional alterations in the urinary proteome, particularly in proteins implicated in metabolic stress, protein processing, and tissue remodeling. MMP3 emerged as the most statistically robust candidate associated with the combined effects of genotype, sex, and diet, while proteins involved in mitochondrial function and protein processing provide additional avenues for future mechanistic investigations. Given that impaired megalin function occurs in inherited and acquired kidney diseases, these findings warrant further investigation of urinary MMP3 as a potential biomarker for early detection and risk stratification of progressive kidney disease, with implications for timely therapeutic intervention.

## METHODS

### Urine collection and sample preparation

Urine samples were collected between 8:00 and 10:00 AM using hydrophobic sand (LabSand; Braintree Scientific) and stored at −80 °C until analysis. For urinary proteomic profiling, proteins from 150 μL of urine were precipitated with trichloroacetic acid, washed with ice-cold acetone, air-dried, and resuspended in lysis buffer. Protein concentrations were measured using the 2-D Quant Kit (Cytiva), with bovine serum albumin as the standard. For each sample, 20 μg of protein was reduced, alkylated, and digested using an S-Trap Micro column with trypsin at an enzyme-to-protein ratio of 1:20 (wt/wt) for 2 hours at 47 °C. Eluted peptides were dried by vacuum centrifugation and reconstituted in 5% acetonitrile containing 0.1% formic acid.

### LC-MS/MS analysis

Peptides were loaded onto a PepMap Neo C18 trap cartridge (300 μm × 5 mm, 5 μm) and separated on an EASY-Spray column (150 mm × 75 μm, 2 μm) using a Vanquish Neo UHPLC system at a flow rate of 0.3 μL/min. Peptide separation was achieved using a multistep gradient from 2% to 55% acetonitrile in 0.1% formic acid over approximately 90 minutes. Peptides were analyzed using an Orbitrap Exploris 240 mass spectrometer (Thermo Fisher Scientific) operated in data-dependent acquisition mode with a 3-second cycle time. Full MS scans (*m/z* 375–1,200) were acquired at a resolution of 60,000. Precursors with charge states of +2 to +4 were isolated using an isolation window of 2 *m/z* units and fragmented by higher-energy collisional dissociation (normalized collision energy, 26%); MS/MS spectra were acquired at a resolution of 15,000.

### Database searching and protein quantification

MS/MS spectra were searched against the UniProt *Mus musculus* database (downloaded in March 2024) using SEQUEST in Proteome Discoverer version 3.1 (Thermo Fisher Scientific), with precursor and fragment mass tolerances of 10 ppm and 0.6 Da, respectively. Carbamidomethylation of cysteine (+57.021 Da) was specified as a fixed modification. Methionine oxidation (+15.995 Da), N-terminal acetylation (+42.011 Da), and N-terminal methionine loss (−131.040 Da) were specified as variable modifications. Chromatographic features were aligned across runs using the Feature Mapper node (maximum retention-time shift, 10 minutes; minimum signal-to-noise ratio, 5). Precursor abundances were determined from chromatographic peak intensities. Protein abundances were calculated using unique and razor peptides assigned to protein groups and normalized to the total peptide amount in each sample. The resulting normalized protein abundances, hereafter referred to as intensities, were exported for all downstream analyses.

### Data matrix and experimental design

The exported matrix contained 1,327 protein groups quantified across 46 mice. Each mouse contributed a single urinary proteomic profile and was treated as the independent experimental unit. Mice were assigned to eight groups defined by genotype, sex, and diet: male normal-diet (ND) WT (*n*=6), male ND KO (*n*=7), male Western-diet (WD) WT (*n*=5), male WD KO (*n*=8), and the four corresponding female groups (*n*=5 each). WT and KO denote PTC-LRP2^+/+^ and PTC-LRP2^−/−^ mice, respectively. Groups are abbreviated by sex (M, male; F, female), genotype, and diet; for example, M-KO-WD denotes male KO mice fed the Western diet.

### Detection and missing-value handling

A protein was considered detected when its exported intensity was finite and greater than zero. Zero, absent, and nonfinite values were classified as nondetections and treated as missing values. These values were not replaced with zero, assigned an arbitrary low intensity, or otherwise imputed.

Detection frequency was calculated separately for each group. A detection threshold of ≥60% was applied, corresponding to detection in at least 3 of 5, 4 of 6, 5 of 7, or 5 of 8 mice, depending on group size. Of the 1,327 proteins, 1,270 met the ≥60% threshold in at least one group. The 584 proteins that met the threshold in all eight groups constituted the core set used for continuous-intensity analyses. The 686 proteins that met the threshold in at least one but not all groups constituted the variable-detection set, whereas the 57 proteins that did not meet the threshold in any group were classified as sparse. The number of proteins detected per mouse was calculated across all 1,327 proteins and summarized as the median and interquartile range (IQR). Per-mouse protein counts reflect the breadth of the detectable urinary proteome but do not quantify total urinary protein concentration or excretion.

### Intensity transformation, normalization, and principal component analysis

Continuous intensity analyses were restricted to the 584 core proteins, and positive intensities were log2-transformed. To generate the primary analysis matrix, the median of the observed log2 intensities for each mouse was subtracted from its observed log2 intensities, and the median of the 46 mouse-level medians was subsequently added back to preserve the overall intensity scale. Sample medians were calculated using observed values only, and missing values remained missing. As a sensitivity analysis, the same total peptide amount–normalized intensities were analyzed after log2 transformation without additional median centering (uncentered log2 matrix). Because both matrices shared the Proteome Discoverer normalization, concordance between them was interpreted as evidence of robustness to additional median centering rather than as independent replication.

Because equal amounts of total protein were digested for every sample and abundances were normalized to total peptide amount, intensities reflect the relative abundance of individual proteins within the analyzed urinary proteome and are expressed in arbitrary units. These intensities do not represent absolute urinary protein concentrations or excretion rates. No additional normalization to urinary albumin, creatinine, urine volume, specific gravity, or osmolality was applied.

Global sample structure was visualized by principal component analysis (PCA) of the 46 × 584 primary matrix. PCA was performed using the nonlinear iterative partial least squares (NIPALS) algorithm, which estimates components from observed values without explicit imputation of missing intensities. Each protein was mean-centered across mice but was not scaled to unit variance. Two components were extracted (maximum number of iterations, 1,000 iterations; convergence tolerance, 10^−9^). The 80% data ellipses based on a multivariate *t* distribution were included for descriptive purposes only and were not used to test group separation.

### Differential abundance analysis

For each of the 584 core proteins, an eight-group cell-means linear model without an intercept was fitted to the log2 intensities, with one coefficient for each genotype-by-sex-by-diet group. Models were fitted using lmFit and contrasts.fit in limma, followed by empirical Bayes moderation using eBayes.

Missing intensities were retained as missing, and each protein was analyzed using all available mouse-level observations. Three primary contrasts were evaluated.

#### Genotype main effect

The genotype main effect was defined as the equally weighted mean of the four KO-minus-WT differences within the sex × diet strata. Proteins were classified as genotype-associated when the primary analysis yielded *q*<0.05 and an absolute log2 fold change >0.5. A genotype association was considered robust to median centering when the uncentered analysis also yielded *q*<0.05 with the same direction of effect.

#### M-KO-WD log2 effect

This effect was defined as the fitted M-KO-WD mean minus the unweighted mean of the M-KO-ND, F-KO-WD, and M-WT-WD means. These reference groups differ from M-KO-WD by diet, sex, and genotype, respectively. The contrast quantifies the difference between the fitted M-KO-WD mean and the average of the three reference group means but does not establish that M-KO-WD differs from each reference group individually. The 46 proteins with a positive log2 effect estimate >0.5 and *q*<0.05 in both the primary and uncentered analyses were selected for functional annotation.

#### Genotype × sex × diet interaction

The three-way interaction tested whether the diet-associated change (WD minus ND) in the genotype effect (KO minus WT) differed between males and females: [(M-KO-WD − M-WT-WD) − (M-KO-ND − M-WT-ND)] − [(F-KO-WD − F-WT-WD) − (F-KO-ND − F-WT-ND)].

Interaction effects were considered robust to median centering when *q*<0.05 in both matrices with a concordant direction of effect.

All differential abundance tests were two-sided moderated *t* tests. For each contrast and analysis matrix, *P* values were adjusted across the 584 core proteins using the Benjamini–Hochberg procedure; no additional correction was applied across contrasts. Benjamini-Hochberg-adjusted *P* values are hereafter reported as *q* values.

### Detection-frequency analyses

Detection status was analyzed separately from continuous intensity. For each of the 1,327 proteins, the proportion of mice in which the protein was detected in M-KO-WD was compared with the corresponding proportions in M-KO-ND, F-KO-WD, and M-WT-WD using two-sided Fisher exact tests. When concordant differences relative to a specified set of two or all three reference groups was required, an intersection-union test was applied. The combined *P* value was defined as the maximum of the component *P* values, and the direction of the detection-frequency difference was required to be concordant across all components. For each detection analysis, *P* values were adjusted separately across the 1,327 proteins using the Benjamini–Hochberg procedure. Protein detection was also compared between KO and WT mice across the four sex × diet strata using a two-sided Cochran–Mantel–Haenszel χ^2^ test without continuity correction.

### Descriptive identification of M-KO-WD-highest proteins

Regardless of the statistical significance of the three-way interaction, a core protein was descriptively classified as M-KO-WD-highest when its fitted mean in M-KO-WD in the primary matrix exceeded the fitted means of all seven other groups. The target margin was defined as the M-KO-WD fitted mean minus the highest fitted mean among the remaining groups. This ranking did not constitute a hypothesis test. The 24 proteins meeting this criterion were considered exploratory candidates, as were the four proteins selected from this set for mouse-level display. Mouse-level plots show total peptide amount–normalized intensities (arbitrary units ÷ 10^6^) for mice in which the protein was detected, summarized as the median and IQR; nondetections are not shown. The displayed *P* and *q* values were derived from the three-way interaction contrast using the primary log2-transformed matrix, rather than from statistical comparisons of the plotted intensities.

### Functional annotation

Over-representation analysis was performed for the 46 proteins with positive M-KO-WD log2 effect estimates > 0.5 and q < 0.05 in both matrices. The background comprised all 584 core proteins, which mapped to 584 unique mouse gene symbols. Mouse Gene Ontology Biological Process (GO:BP) and Reactome gene sets were obtained from MSigDB version 2026.1 using msigdbr version 26.1.0. Gene sets containing 3 to 250 genes represented in the background set were evaluated using one-sided Fisher exact tests. Fold enrichment was calculated as the proportion of candidate proteins annotated to a term divided by the corresponding proportion of background proteins. *P* values were adjusted using the Benjamini–Hochberg procedure separately within the GO:BP and Reactome collections.

No term reached *q*<0.05. The four GO terms displayed were selected post hoc from terms with nominal *P*<0.05 based on their biological relevance to the renal and cardiovascular focus of the study and the limited overlap among their candidate protein sets. Pairwise overlap was quantified using the Jaccard index (range, 0–0.235). Accordingly, the displayed terms are presented as exploratory functional annotations rather than as evidence of statistically significant functional enrichment or pathway activation.

### Software and data availability

Axis compression in volcano plots was applied solely for visualization; all statistical analyses were performed using the original, uncompressed log2 effect estimates and associated statistical values. Analyses were performed using R version 4.6.0, limma version 3.68.4, and msigdbr version 26.1.0. The mass spectrometry proteomics data are being deposited in the ProteomeXchange Consortium via the PRIDE repository.

## Abbreviations

LRP2: Low-density lipoprotein receptor-related protein 2
PTC: Proximal tubule cells
RAS: Renin-angiotensin system

## MAJOR RESOURCES TABLES

**Table 1.** Mouse Models Used in This Study.

| **Strain** | **Background Strain** | **Sex** | **Other Information** |
|---|---|---|---|
| PTC-LRP2<sup>+/+</sup><br>(*Ndrg1-Cre ERT20/0; Lrp2f/f*) | C57BL/6J | Male and Female | Breeding Scheme:<br>Male: *Ndrg1-Cre ERT2+/0; Lrp2f/f*<br>Female: *Ndrg1-Cre ERT20/0; Lrp2f/f*<br>Offspring:<br>*Ndrg1-Cre ERT2+/0; Lrp2f/f and Ndrg1-Cre ERT2+/0; Lrp2f/f* littermates |
| PTC-LRP2<sup>-/-</sup><br>(*Ndrg1-Cre ERT2+/0; Lrp2f/f*) |  |  |  |

**Table 2.** Primary Antibodies for Immunostaining.

| **Antibody** | **Vendor** | **Cat #** | **Working Concentration** |
|---|---|---|---|
| Rb pAb - megalin | abcam | ab76969 | 0.3 ug/mL |

**Table 3.**
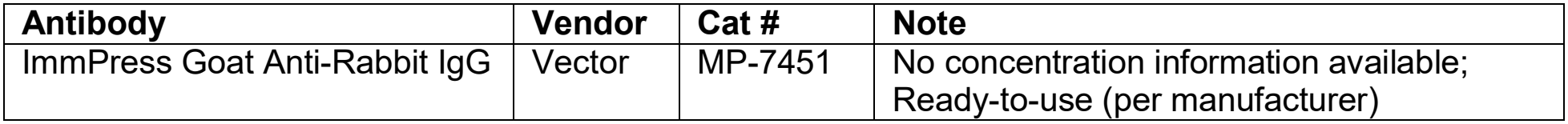
Secondary Antibodies for Immunostaining.

| **Antibody** | **Vendor** | **Cat #** | **Note** |
|---|---|---|---|
| ImmPress Goat Anti-Rabbit IgG | Vector | MP-7451 | No concentration information available; Ready-to-use (per manufacturer) |

**ARRIVE Essential 10 Checklist**

| **Item** | **Application** |
|---|---|
| Ethics | Approved by the University of Kentucky IACUC (Protocol #: 2018-2968) |
| Sex | Described in figure legends |
| Inclusion criteria | Based on genotype, sex, age, and overall health appearance |
| Exclusion criteria | Based on inconsistent genotypes between pre-study and post-study verification, and medical cases reported by a veterinarian |
| Sample size | Described in figure legends |
| Sample size calculation | None |
| Primary endpoint | Urine proteome |
| Randomization | Study mice were numbered and grouped randomly based on their genotype and sex. |
| Blinding | None |
| Statistical analysis | Analyses were performed in R 4.6.0. Each mouse was the experimental unit in a 2×2×2 factorial design. Positive intensities of 584 core proteins (≥60% detection in every group) were log2-transformed and sample-median centered without imputation, and fitted with an eight-cell no-intercept limma (version 3.68.4) model using robust, intensity-trended empirical-Bayes moderation; uncentered data provided sensitivity analyses. Contrasts used two-sided moderated *t* tests, with Benjamini–Hochberg (BH) q<0.05 per contrast defining significance; protein screens additionally required \|log2FC\|>0.5. Detection frequencies used two-sided Fisher's exact and intersection-union tests (BH-corrected).The tGFR used an exact two-sided Wilcoxon rank-sum test. Enrichment used one-sided Fisher's exact tests against the core background with database-specific BH correction. Plots show individual mice, medians, and interquartile ranges. |
| Statistical method | Described in figure legends |
| Data availability | Urine proteomics data have been deposited in xxx. Raw data and related analysis supporting the findings of this study are also available from the corresponding authors upon reasonable request. |

## FIGURE LEGENDS

**Figure.**
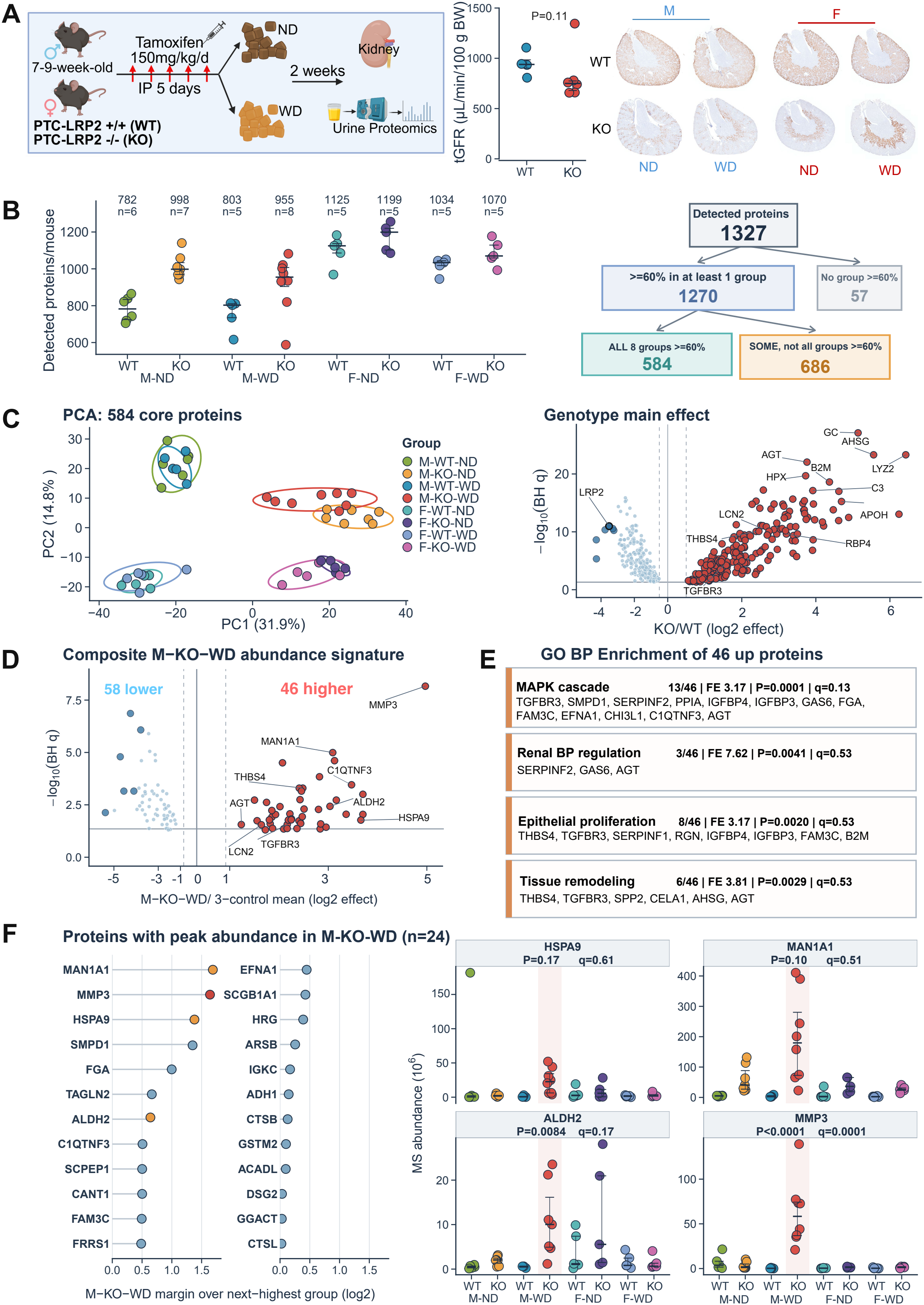
Urinary proteomic profiling of PTC-LRP2 genotype interactions with sex and diet. **A**. Experimental design and validation. Male and female PTC-LRP2+/+ (WT) and PTC-LRP2-/- (KO) littermates received intraperitoneal injections of tamoxifen (150 mg/kg/day) for 5 consecutive days. Urine was collected 1 day before termination. Two weeks after the final tamoxifen injection, mice were fed either a normal diet (ND) or Western diet (WD) for 2 weeks. Urine was collected 1 day before study termination. Transcutaneous glomerular filtration rate (tGFR) was measured in male mice fed WD (WT, n=4; KO, n=6) and analyzed by Wilcoxon rank-sum test. Megalin immunostaining was performed on paraffin-embedded kidney sections. **B**. Number of urinary proteins detected by mass spectrometry (MS) in each group (Left) and inclusion criteria for proteomic analysis (Right). **C**. NIPALS principal component analysis (PCA, Left) and volcano plot (Right) of the genotype effect, defined as the mean KO versus WT contrast across the 4 sex-by-diet strata. **D**. Composite urinary protein abundance signature of male PTC-LRP2-/- mice fed WD (M-KO-WD). Core proteins are plotted according to the mean of the contrasts between M-KO-WD and the 3 corresponding control groups: M-WT-WD, F-KO-WD, and M-KO-ND. Red and blue symbols indicate proteins with higher and lower relative abundance, respectively, based on a Benjamini-Hochberg (BH)-adjusted q < 0.05 and an absolute log_2_ effect size > 0.5 in the primary analysis. Outlined symbols denote proteins that met the same false discovery rate (FDR), effect size, and directionality criteria in the uncentered log2 sensitivity analysis. **E**. Gene Ontology biological process (GO:BP) terms enriched among proteins with higher abundance in the M-KO-WD group. Over-representation analysis (ORA) of GO:BP terms was performed for the 46 proteins with higher abundance in M-KO-WD using Fisher’s exact test. Fold enrichment (FE) was calculated relative to the background set of 584 proteins. **F**. Proteins with the highest estimated abundance in the M-KO-WD group across all 8 experimental groups (left) and individual abundance profiles of the 4 selected proteins (right).

## SOURCE OF FUNDING

This research work was supported by the National Heart, Lung, and Blood Institute of the National Institutes of Health (R35HL155649) and the American Heart Association MERIT award (23MERIT1036341). Liyuan Zhu is supported by an American Heart Association Postdoctoral Fellowship award (26POST1563978).

## DISCLOSURES

Motoko Yanagita has received research grants from Mitsubishi Tanabe Pharma and Boehringer Ingelheim. The other authors have declared that they have no relevant conflicts of interest.

